# Multimodal MRI reveals distinct radial patterns of cortical microstructure associated with birth timing

**DOI:** 10.64898/2026.12.11.773444

**Authors:** Bo Li, Camilo Jaimes, Sergio Valencia, Lana Pierotich, Yuhuan Lu, Caitlin K. Rollins, Simon K. Warfield, P. Ellen Grant, Davood Karimi

## Abstract

Late gestation is marked by rapid differentiation of the human cerebral cortex. Its laminar organization makes radial position a meaningful dimension of maturation. Preterm birth shifts part of this development into the extrauterine environment, where dysmaturation may occur without overt brain injury. We analyzed diffusion MRI profiles across cortical depth in 64 preterm- and 281 term-born infants at comparable postmenstrual ages, alongside myelin-sensitive structural MRI profiles in a subset of 304 infants. Prematurity-associated differences varied across depth and MRI contrasts. Diffusion profile shape differed between groups even when the regional depth averages were similar. Group differences in free-water-eliminated mean diffusivity were more pronounced toward the cortex–white matter interface, while T1w/T2w ratio was lower throughout the cortical ribbon in preterm-born infants. For a given postmenstrual age at scan, these phenotypes also varied with gestational age at birth, even among infants born at term. Neonatal diffusion profiles showed region-specific associations with receptive language at approximately 19 months. These findings link birth timing to the radial organization of the developing human cortex and provide a basis for investigating its subsequent developmental trajectories and functional significance.

## Introduction

During late gestation, the human cerebral cortex undergoes rapid cellular differentiation and circuit formation. Histological studies have documented extensive growth and branching of pyramidal-cell dendrites, progressive ingrowth of afferent fibers, and synaptogenesis, with developmental timing varying across cortical layers and regions [1–3]. These processes contribute to the evolving laminar organization of the cortical plate and underlie the spatially heterogeneous maturation of the developing cortex.

Preterm birth occurs while these developmental processes are still underway, shifting part of late-gestational cortical maturation to the extrauterine environment. Beyond the risk of destructive brain injury, preterm birth is associated with disturbances in ongoing brain development, a concept referred to as cerebral dysmaturation [4, 5]. Neuropathological observations in preterm infants and experimental studies have identified disturbances in neuronal maturation and dendritic development even in the absence of substantial neuronal loss [5–7]. At the clinical level, cognitive difficulties can occur in very preterm-born children despite normal MRI findings at term-equivalent age [8].

MRI studies have characterized prematurity-associated differences in cortical growth and geometry, including altered surface expansion relative to cerebral volume, regional differences in cortical thickness, and changes in growth trajectories extending into adolescence [9–12]. Beyond these macroscopic features, the laminar architecture of the cerebral cortex motivates investigating how tissue properties are organized along the radial axis. Intracortical MRI profiles characterize variation between the pial surface and the cortex–white matter interface through their overall level and depth-dependent shape. A recent neonatal study using the myelin-sensitive T1w/T2w ratio demonstrated that cortical-depth profiles vary with gestational age at birth and postnatal duration, with distinct regional patterns [13].

Diffusion-weighted and structural MRI characterize different aspects of cortical tissue maturation. Diffusion tensor imaging (DTI), diffusion kurtosis imaging (DKI), and multicompartment models, including DIAMOND and neurite orientation dispersion and density imaging (NODDI), have revealed age- and region-dependent variations in neonatal cortical microstructure [14–19]. Free-water modeling further distinguishes modeled isotropic water contributions from tissue-related diffusion [20], while quantitative relaxation measurements and the T1w/T2w ratio provide structural MRI contrasts [21, 22]. Multimodal studies have also demonstrated regionally varying developmental patterns in cortical gray matter and adjacent superficial white matter [23, 24]. How prematurity-associated differences in cortical-depth organization vary across these complementary MRI contrasts remains largely unknown.

Here, we investigated cortical-depth MRI phenotypes associated with preterm birth in the developing Human Connectome Project (dHCP) neonatal cohort [26]. The analysis included preterm- and term-born infants without major radiologically apparent brain abnormalities, with the two groups balanced for postmenstrual age (PMA) at MRI and sex. We integrated measures derived from standard DTI and free-water elimination modeling along with myelin-sensitive T1w/T2w contrast within a common cortical-depth framework. We evaluated whether group differences involved overall profile level, depth-dependent shape, or both, and how these differences varied across cortical regions and MRI measures. At a given developmental stage (defined by PMA), we assessed how cortical-depth profiles varied with gestational age at birth and whether this variation was also evident among infants born at term. We also tested associations between neonatal cortical-depth profiles and subsequent neurodevelopmental outcomes.

## Results

### Study cohort and cortical imaging framework

The diffusion MRI cohort comprised 345 infants from the dHCP [26]: 64 born preterm (34.4% female; gestational age at birth, 32.15 ± 3.42 weeks) and 281 born at term (34.2% female; 39.85 ± 1.30 weeks; Fig. 1A). Eligibility required a radiology score of 1 or 2, indicating normal appearances for age or incidental findings considered unlikely to affect clinical outcome or analysis. The term-born group was selected to match the distribution of PMA at scan in the preterm-born group (41.11 ± 1.86 and 41.14 ± 1.77 weeks; Fig. 1B). The T1w/T2w ratio was available for 304 of these infants (53 preterm-born and 251 term-born). Additional cohort characteristics and details of the frequency balancing procedure are provided in Supplementary Section S1.

**Figure 1:**
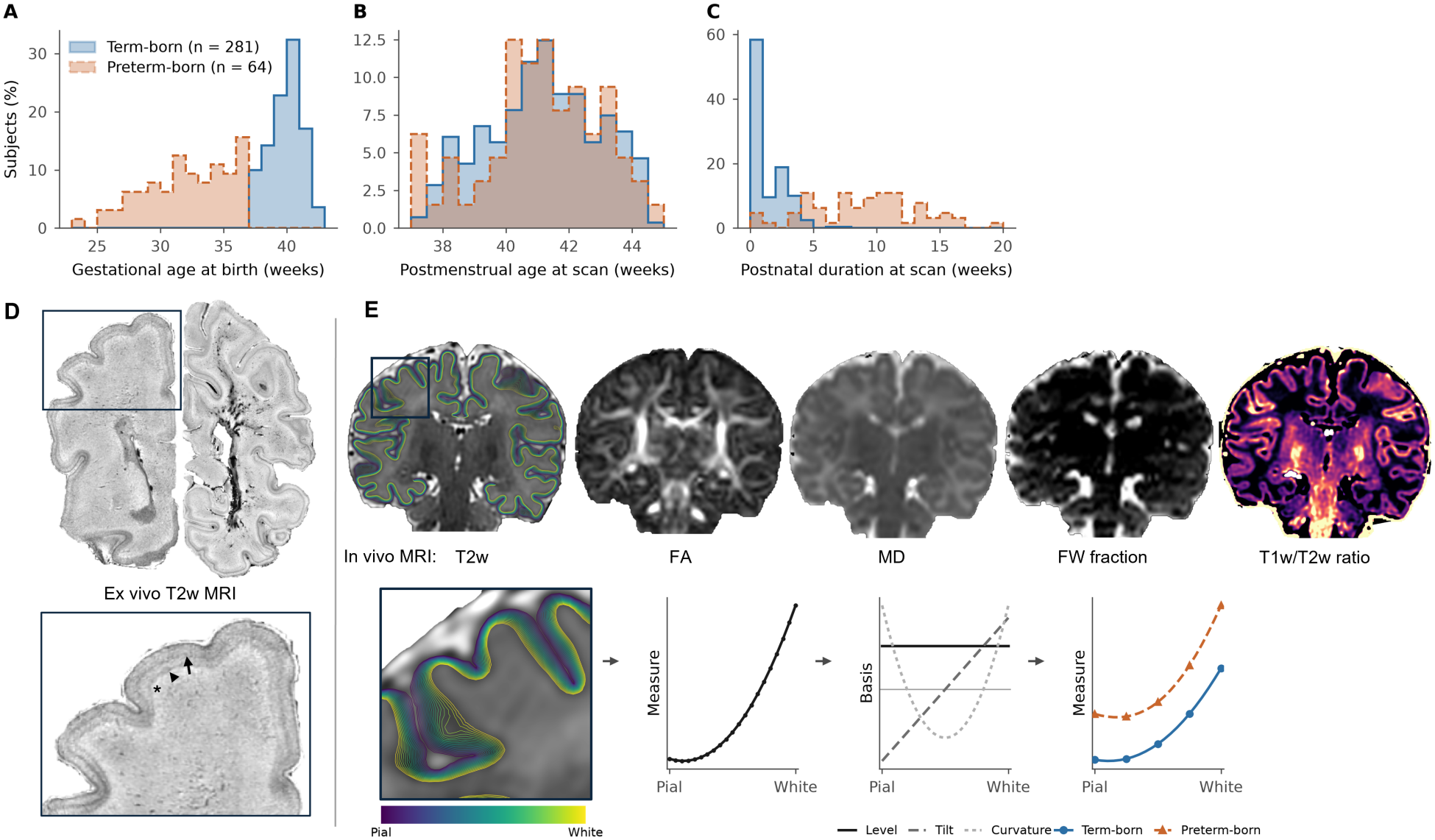
Study cohort and cortical-depth analysis framework. Distributions of gestational age at birth (**A**), postmenstrual age at scan (**B**), and postnatal duration at scan (**C**) by birth group. **D**, Postmortem ex vivo T2w MRI at 0.1 mm isotropic resolution [25], showing fetal cerebral hemispheres at 29 (left) and 33 (right) gestational weeks. The arrow, arrowhead, and asterisk in the magnified view highlight laminar features of the cortical plate and subplate, potentially reflecting cytoarchitectonic reorganization accompanying cortical afferent ingrowth. **E**, In vivo T2w MRI with reconstructed pial and white matter surfaces, alongside maps of fractional anisotropy (FA), mean diffusivity (MD), free-water (FW) fraction, and T1w/T2w ratio. MRI measures were sampled at 21 equally spaced relative depths between paired vertices. Each regional depth profile was fitted with a quadratic function of depth. The three coefficients (level, tilt, and curvature) were used jointly for group comparison.

We characterized cortical-depth variation by sampling the diffusion-derived measures and T1w/T2w ratio at 21 equally spaced relative depths between the pial and white matter surfaces in each infant’s native space (Fig. 1E). Regional medians at each depth yielded a profile for each of six cortical regions per hemisphere: frontal, parietal, temporal, occipital, insular, and cingulate cortex. We approximated each profile with a quadratic function characterized by three coefficients: level, corresponding to the depth average, and tilt and curvature, jointly describing profile shape. This representation allowed us to distinguish differences in overall MRI measurements from differences in their distribution across cortical depth, including shape differences between profiles with similar depth averages.

We also compared cortical morphology between birth groups, with adjustment for PMA at scan and sex. Preterm-born infants had greater whole-cortex thickness (+0.037 mm, approximately 2.7%; *P* = 1.4 × 10^−9^), with higher thickness in all 12 region–hemisphere units. Whole-cortex gray matter volume was also greater (+4.7%; *P* = 4.8 × 10^−4^), whereas surface area did not differ significantly between groups (+1.1%; *P* = 0.35). Estimated intracranial volume (ICV) was 5.6% greater in preterm-born infants. After additional adjustment for ICV, preterm-born infants had lower whole-cortex surface area (−3.8%; *P* = 3.9 × 10^−12^) and lower gray matter volume in bilateral parietal and temporal cortex. These findings indicate differences in cortical morphology relative to overall intracranial size. Morphological measurements across scan age and detailed regional comparisons are provided in Supplementary Section S3.

### Preterm birth is associated with widespread cortical diffusion differences

Cortical diffusion profiles differed between preterm- and term-born infants in 49 of the 60 combinations of cortical region, hemisphere, and diffusion measure after adjustment for PMA at scan and sex, with Benjamini-Hochberg (BH) correction for multiple comparisons (*Q* < 0.05; Fig. 2A). These comparisons jointly evaluated the three profile coefficients (level, tilt, and curvature) for five diffusion measures across six cortical regions in each hemisphere: fractional anisotropy (FA) and mean diffusivity (MD) from standard DTI, their free-water-eliminated counterparts (FWE-FA and FWE-MD), and free-water fraction (FW).

**Figure 2:**
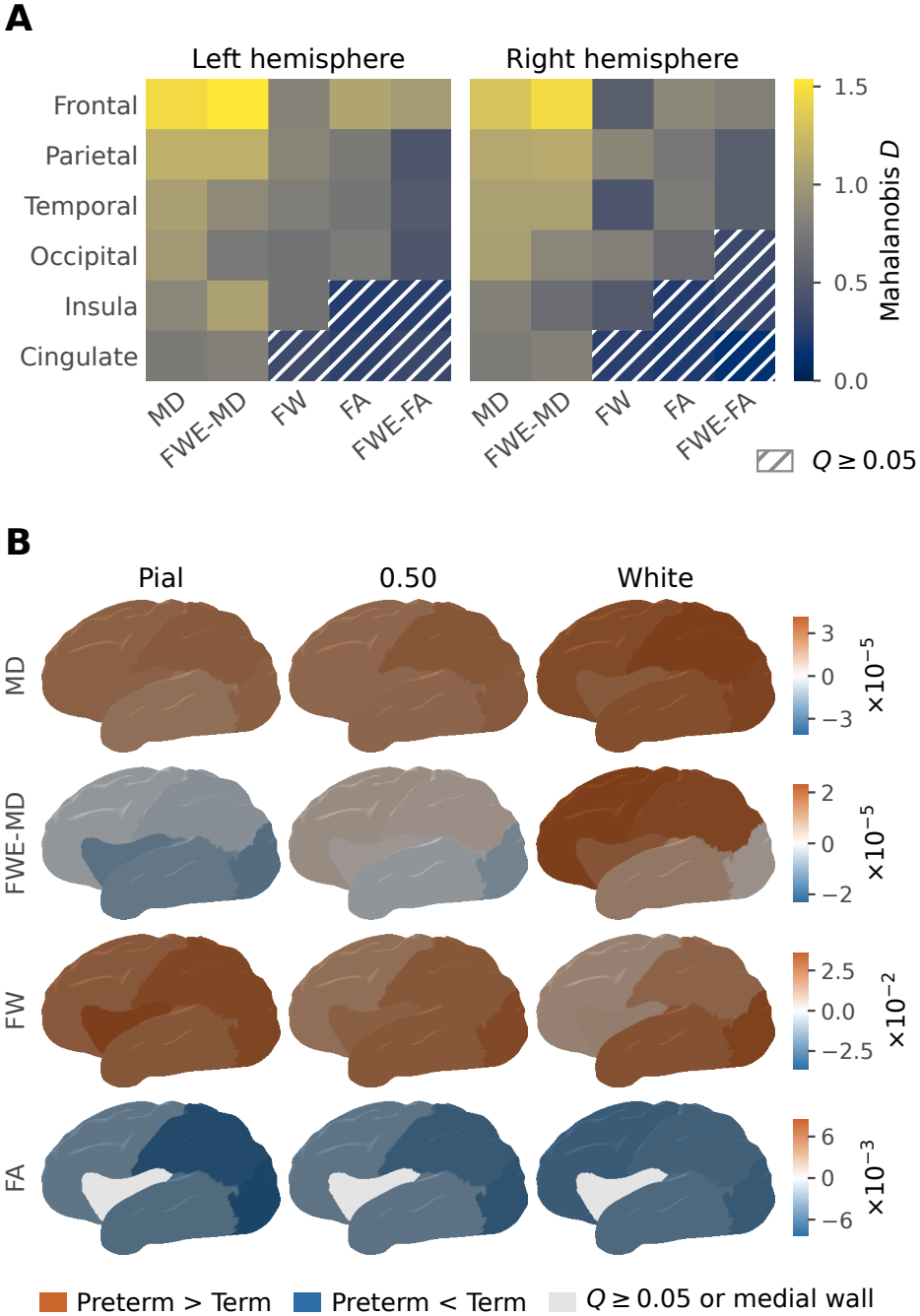
Preterm birth is associated with widespread differences in cortical diffusion properties at term-equivalent age. **A**, Mahalanobis distance (*D*) quantifies the magnitude of preterm–term differences in cortical-depth profiles across regions, hemispheres, and diffusion measures; hatching denotes *Q* ≥ 0.05. **B**, Adjusted preterm-minus-term differences at relative cortical depths of 0, 0.5, and 1, corresponding to the pial surface, mid-cortical depth, and white matter surface. Left-hemisphere lateral views are shown. Warm colors indicate higher values in preterm-born neonates, cool colors lower values, and gray denotes *Q* ≥ 0.05 or medial wall. Models were adjusted for PMA at scan and sex.

Overall, preterm-born infants showed higher MD and FW fraction, while lower FA and FWE-FA. Differences in MD and FWE-MD were widespread, reaching statistical significance in all 12 region–hemisphere pairs, followed by FW in 10 pairs, FA in eight, and FWE-FA in seven. Mahalanobis distance (*D*), which measures group separation relative to residual variability, was greatest in frontal cortex (mean *D* = 1.09), followed by parietal cortex (*D* = 0.88), and smallest in cingulate cortex (*D* = 0.47), when averaged across the five diffusion measures in both hemispheres (Fig. 2A). Regional maps at three representative cortical depths illustrated higher MD and FW while lower FA in preterm-born infants (Fig. 2B). FWE-MD showed a distinct depth-dependent pattern, with generally higher values toward the cortex–white matter interface and regional variation in the direction of group differences at more superficial depths.

Omitting sex from the regression model or adding radiology score as a covariate did not change which profiles differed significantly after BH correction. Seven of the 60 diffusion profiles showed nominal group-by-sex interactions (*P* < 0.05), but none remained significant after BH correction (minimum *Q* = 0.252; Supplementary Section S4). With only 22 preterm-born females, the analysis had limited power to detect moderate sex-related variation in the group differences.

### Cortical-depth profiles reveal diffusion differences beyond regional averages

Next, we investigated whether the observed prematurity-associated differences in cortical diffusion profiles involved overall level, depth-dependent shape, or both. To distinguish these components, we tested the level coefficient and jointly tested the tilt and curvature coefficients using the same adjusted regression model (Fig. 3A). Profile shape differed between birth groups in 46 of 60 region–hemisphere–measure profiles after BH correction (*Q* < 0.05), including 15 without significant level differences. In these profiles, diffusion properties differed in their radial distribution even when the regional depth averages were similar. This distinction was particularly pronounced for FWE-MD, which showed shape differences in all 12 region–hemisphere pairs but level differences in only four. In comparison, MD showed both level and shape differences in all 12 pairs.

**Figure 3:**
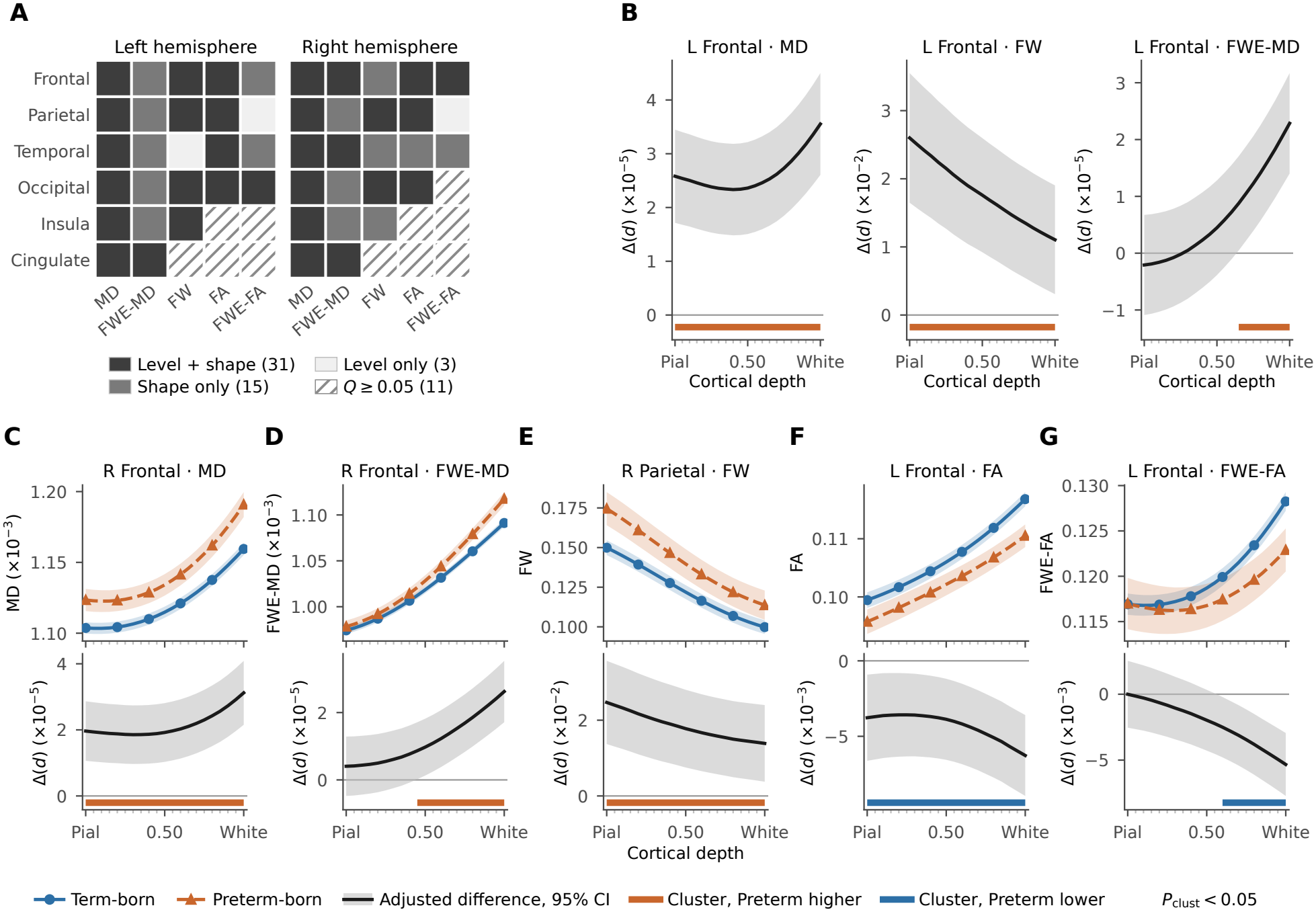
Cortical diffusion differences show depth-dependent organization. **A**, Classification of regional diffusion profiles by significant level and/or shape differences. Hatching denotes profiles for which the joint test of all three coefficients yielded *Q* ≥ 0.05. **B**, Adjusted preterm-minus-term differences, Δ̂(*d*), for MD, FW fraction, and FWE-MD in left frontal cortex, obtained from linear regressions at the 21 sampled depths. **C–G**, Group depth profiles and corresponding adjusted differences for selected regions with significant shape differences in each diffusion measure. Shaded bands denote 95% confidence intervals; colored horizontal bars indicate significant depth clusters (*P*_clust_ < 0.05). Models were adjusted for PMA at scan and sex.

To characterize how group differences varied across the cortical ribbon, we estimated the adjusted preterm-minus-term difference at each of the 21 sampled depths. In left frontal cortex, the MD difference was positive across the cortical ribbon, while the positive FW difference decreased toward the cortex–white matter interface (Fig. 3B). FWE-MD showed a distinct pattern, with the group difference increasing from near zero at the pial surface to positive values toward the cortex–white matter interface. Depth-dependent differences in diffusivity remained evident after free-water elimination. Additional examples across cortical regions and diffusion measures are shown in Fig. 3C–G.

Using the original 21-point profiles, we applied cluster-based permutation tests to identify contiguous depth intervals with statistical evidence of group differences. Of the 49 profiles with significant overall group differences, 37 contained significant depth clusters (*P*_clust_ < 0.05; Fig. 3C–G), including 27 spanning the entire cortical ribbon. For MD, 11 of the 12 significant clusters spanned the full cortical ribbon. In contrast, all six significant FWE-MD clusters began at intermediate cortical depths and extended to the white matter surface. These findings reveal broadly distributed differences in conventional diffusivity and a distinct pattern of FWE-MD differences toward the cortex–white matter interface. Group depth profiles and localization results for all cortical regions are provided in Supplementary Section S5.

### The T1w/T2w ratio is lower across the cortical ribbon in preterm-born infants

To assess whether prematurity-associated cortical differences were also evident in structural MRI, we applied the same cortical-depth framework to the myelin-sensitive T1w/T2w ratio [27, 28]. After adjustment for PMA at scan and sex, T1w/T2w profiles differed between birth groups in all 12 region–hemisphere pairs (BH-adjusted *Q* ≤ 7.1 × 10^−14^). Preterm-born infants showed lower depth-average T1w/T2w ratios in all 12 pairs. Significant depth clusters extended from the pial surface to the white matter surface in every pair (*P*_clust_ ≤ 3 × 10^−4^; Fig. 4A). Shape differences were also detected in 10 of the 12 pairs after BH correction (*Q* < 0.05). The group differences were generally larger near the cortical surfaces and smaller at intermediate depths.

**Figure 4:**
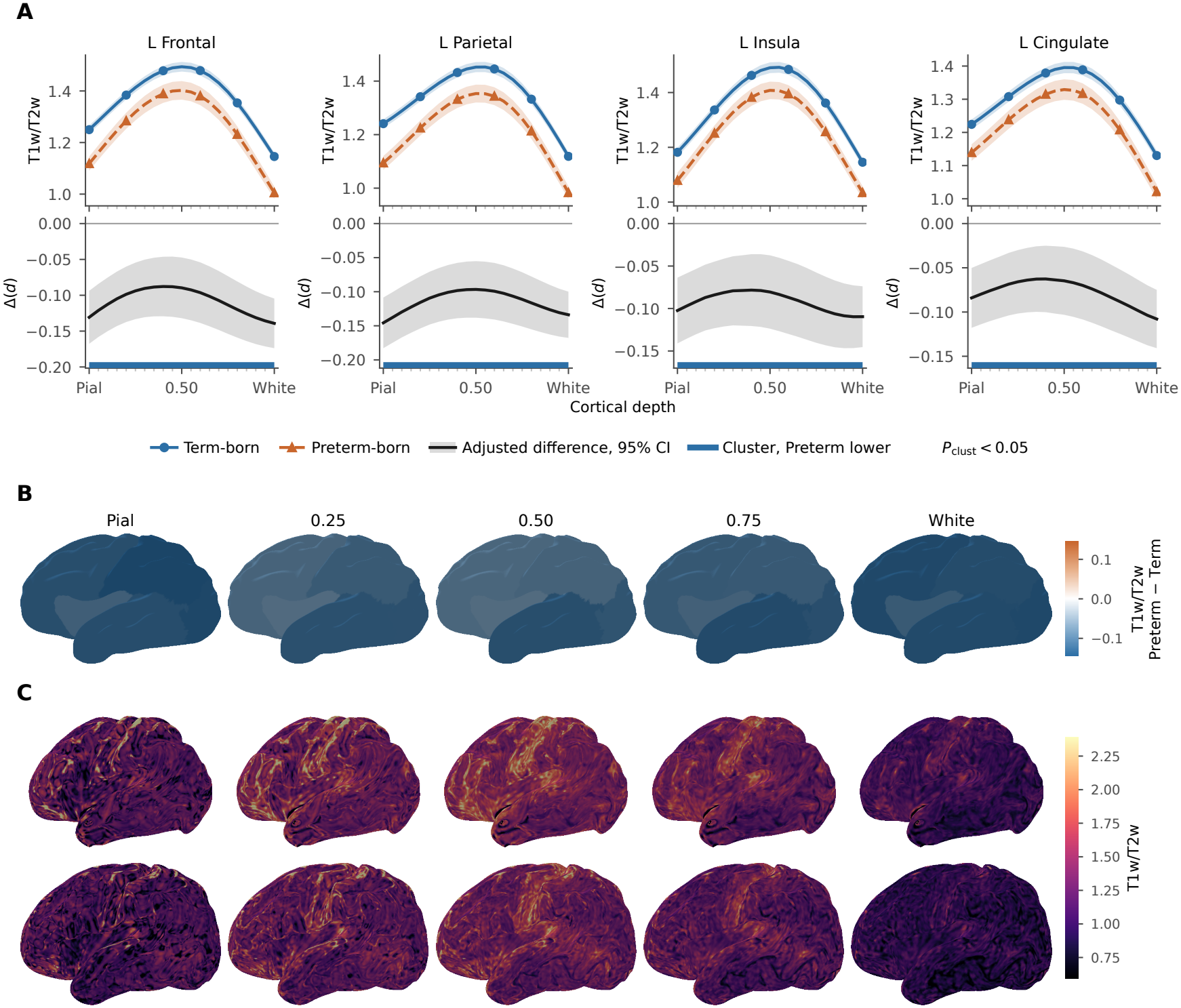
Preterm birth is associated with lower T1w/T2w ratios throughout the cortical ribbon. **A**, T1w/T2w depth profiles and corresponding adjusted preterm-minus-term differences for four left-hemisphere regions with significant shape differences. Shaded bands denote 95% confidence intervals. Blue bars indicate significant depth clusters (*P*_clust_ < 0.05). **B**, Adjusted preterm-minus-term differences mapped to the left lateral cortical surface at five relative depths between the pial and white matter surfaces. **C**, Individual T1w/T2w maps at the same depths for a term-born infant (born at 39.4 weeks; scanned at 40.57 weeks) and a preterm-born infant (born at 33.3 weeks; scanned at 40.43 weeks). Models in **A–B** were adjusted for PMA at scan and sex.

Regional maps illustrated the widespread pattern of lower T1w/T2w ratios in preterm-born infants across cortical regions and sampled depths (Fig. 4B). Maps from a term-born and a preterm-born infant scanned at similar PMA provided individual examples of the cortical T1w/T2w contrast and its variation across depth (Fig. 4C).

We also assessed the influence of bias-field correction on T1w/T2w measurements. Repeated scans of the same infants showed greater consistency in relative regional T1w/T2w levels after bias-field correction, while normalized depth-profile shapes remained similar. Bias-field correction also introduced a global intensity rescaling factor into the ratio. Its estimated group difference was in the opposite direction to the observed T1w/T2w difference, suggesting that intensity rescaling did not account for the lower ratios in preterm-born infants (Supplementary Section S6).

### At a given PMA, cortical depth profiles vary with birth timing

To extend the preterm–term comparison beyond the clinical cutoff of 37 weeks, we investigated cortical-depth profiles in relation to gestational age at birth as a continuous variable. Using a linear regression model, we estimated the profile difference associated with one week earlier birth for a given PMA at scan, adjusting for sex. Associations were significant in 51 of 60 diffusion profiles after BH correction (*Q* < 0.05), including all 12 region–hemisphere pairs for MD and FWE-MD, 11 for FW fraction, and eight each for FA and FWE-FA. All 12 T1w/T2w profiles also showed significant associations (*Q* ≤ 2.7 × 10^−16^). Figure 5A shows the magnitude of these associations, quantified by Mahalanobis distance.

**Figure 5:**
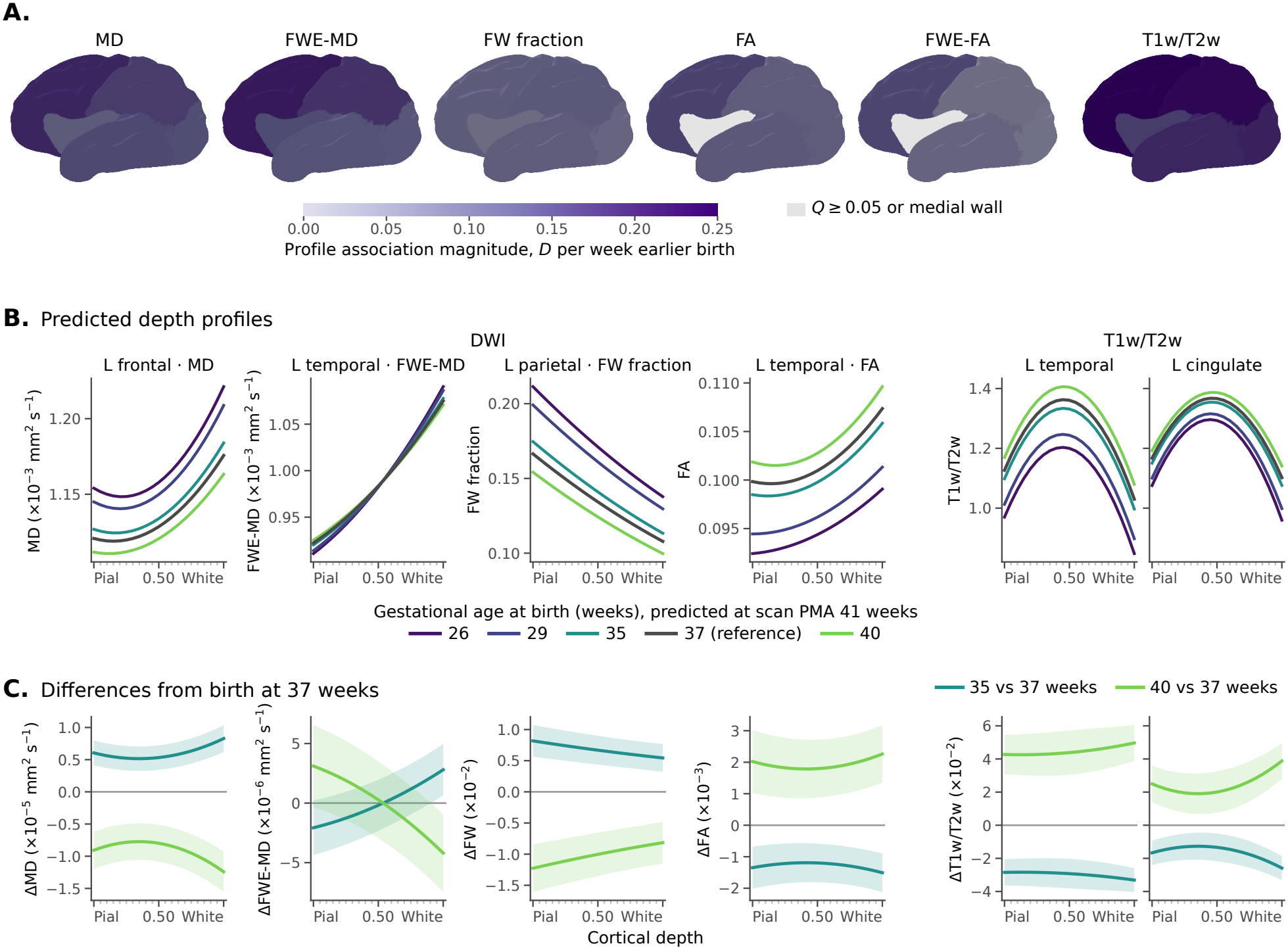
Cortical-depth profiles vary with gestational age at birth at a given PMA. **A**, Magnitude of regional profile associations with one week earlier birth, quantified by Mahalanobis distance (*D*) and mapped to the left lateral cortical surface. Gray denotes regions with *Q* ≥ 0.05 in the joint profile test and the medial wall. **B**, Cortical-depth profiles predicted by the linear model for selected gestational ages at birth, with PMA at scan fixed at 41 weeks and sex averaged within each imaging cohort. **C**, Differences between profiles predicted for birth at 35 or 40 weeks and the reference profile for birth at 37 weeks. The same regional profiles are shown in **B** and **C**. Shaded bands denote pointwise 95% confidence intervals.

Among profiles with significant birth-age associations, earlier birth corresponded to higher estimated depth averages for MD and FW, and lower averages for FA, FWE-FA, and T1w/T2w. These directions were consistent with the preterm–term differences. For FWE-MD, earlier birth corresponded to higher estimated depth averages in 10 of the 12 region–hemisphere pairs, with significant associations in five. In bilateral occipital cortex, the estimates were in the opposite direction, but neither association was significant (left *P* = 0.42; right *P* = 0.61).

Profile shape also varied with birth age in 47 of 60 diffusion profiles and in all 12 T1w/T2w profiles (BH-adjusted *Q* < 0.05; Supplementary Section S7). For FWE-MD, this association extended to all 12 region–hemisphere pairs, including bilateral occipital cortex.

To visualize the birth-age associations across cortical depth, we reconstructed profiles for selected gestational ages at birth with PMA at scan fixed at 41 weeks (Fig. 5B). Using birth at 37 weeks as the reference, we further calculated profile differences for birth at 35 and 40 weeks (Fig. 5C). Earlier birth corresponded to higher MD in left frontal cortex, with larger differences toward the cortex–white matter interface. In left parietal cortex, FW was higher with earlier birth, with larger differences near the pial surface. Left temporal FA was lower with earlier birth, and the differences were relatively uniform across depth. Left temporal FWE-MD showed a distinct pattern, with the predicted profiles crossing near mid-cortical depth. Relative to birth at 37 weeks, the profile predicted for birth at 35 weeks had lower FWE-MD near the pial surface but higher values toward the cortex–white matter interface. The profile predicted for birth at 40 weeks showed the opposite pattern.

For T1w/T2w, earlier birth corresponded to lower predicted values at every sampled depth in all 12 region–hemisphere pairs. The estimated reduction in depth-average T1w/T2w per week of earlier birth ranged from 0.6% to 1.1% relative to birth at 40 weeks. The left temporal and cingulate profiles illustrate regional differences in this association (Fig. 5B,C). The average difference across depth was larger in temporal cortex, but the magnitude of the difference varied more with depth in cingulate cortex.

The magnitude of these associations was not always constant across gestational ages at birth. Nonlinear regression using restricted cubic splines identified departures from linearity in 29 of 60 diffusion profiles and all 12 T1w/T2w profiles (BH-adjusted *Q* < 0.05; Supplementary Section S7). Therefore, the linear per-week estimates provide an overall summary of the birth-age associations.

The association between birth timing and the radial organization of cortical MRI properties extended to infants born at term. Within this group, profile shape varied with birth age in 46 of 60 diffusion profiles and 11 of 12 T1w/T2w profiles at a given PMA at scan (BH-adjusted *Q* < 0.05). For FWE-MD, earlier birth corresponded to a greater increase from the pial surface to the cortex–white matter interface across all six cortical regions in both hemispheres. This pattern persisted with quadratic adjustment for PMA at scan and after excluding infants scanned more than four weeks after birth (Supplementary Section S7).

### Regional diffusion MRI profiles are associated with later receptive language

To investigate whether cortical imaging phenotypes at term-equivalent age were related to later neurodevelopment, we tested associations with five outcomes from the Bayley Scales of Infant and Toddler Development, Third Edition (Bayley-III) [29]: receptive language, expressive language, fine motor, gross motor, and cognition. The analysis included 269 participants with diffusion MRI profiles and 236 with T1w/T2w profiles. Bayley-III assessments took place at a mean chronological age of 19.44 ± 2.38 months in the diffusion MRI subset and 19.40 ± 2.33 months in the T1w/T2w subset. We used the released age-standardized Bayley-III scores, which accounted for prematurity by subtracting the duration of prematurity from chronological age when determining the age reference for preterm-born children.

To investigate the joint associations of the five diffusion MRI measures with neurodevelopment, we combined their level, tilt, and curvature coefficients into 15 features for each cortical region in each hemisphere. We used principal component analysis (PCA) to reduce redundancy among these features. The resulting seven principal components formed a regional diffusion MRI fingerprint, retaining 90.3–93.5% of the variance in the standardized features. For T1w/T2w ratio, we used the three profile coefficients directly. Both imaging representations were tested for associations with each developmental outcome using linear regression adjusted for PMA at scan and sex. Age correction of Bayley-III scores does not necessarily remove differences in outcomes between birth groups. Given the group differences in cortical imaging phenotypes, we also assessed imaging–outcome associations with birth group included as an additional covariate.

Regional diffusion MRI fingerprints in bilateral frontal and temporal cortex were associated with receptive language (BH-adjusted *Q* = 0.0489; partial *R*^2^ = 0.064–0.071; Fig. 6A). In each of these regions, the diffusion MRI features accounted for 6.4–7.1% of the variance in receptive language scores unexplained by PMA at scan and sex. Nominal associations (*P* < 0.05) with receptive and expressive language were observed in frontal and temporal cortex and the right insula. With additional adjustment for birth group, the regional pattern changed little, but no association remained significant after BH correction (minimum *Q* = 0.0776). No T1w/T2w association with the developmental outcomes reached nominal significance under either model (all *P* ≥ 0.05; maximum partial *R*^2^ = 0.024; Fig. 6B).

**Figure 6:**
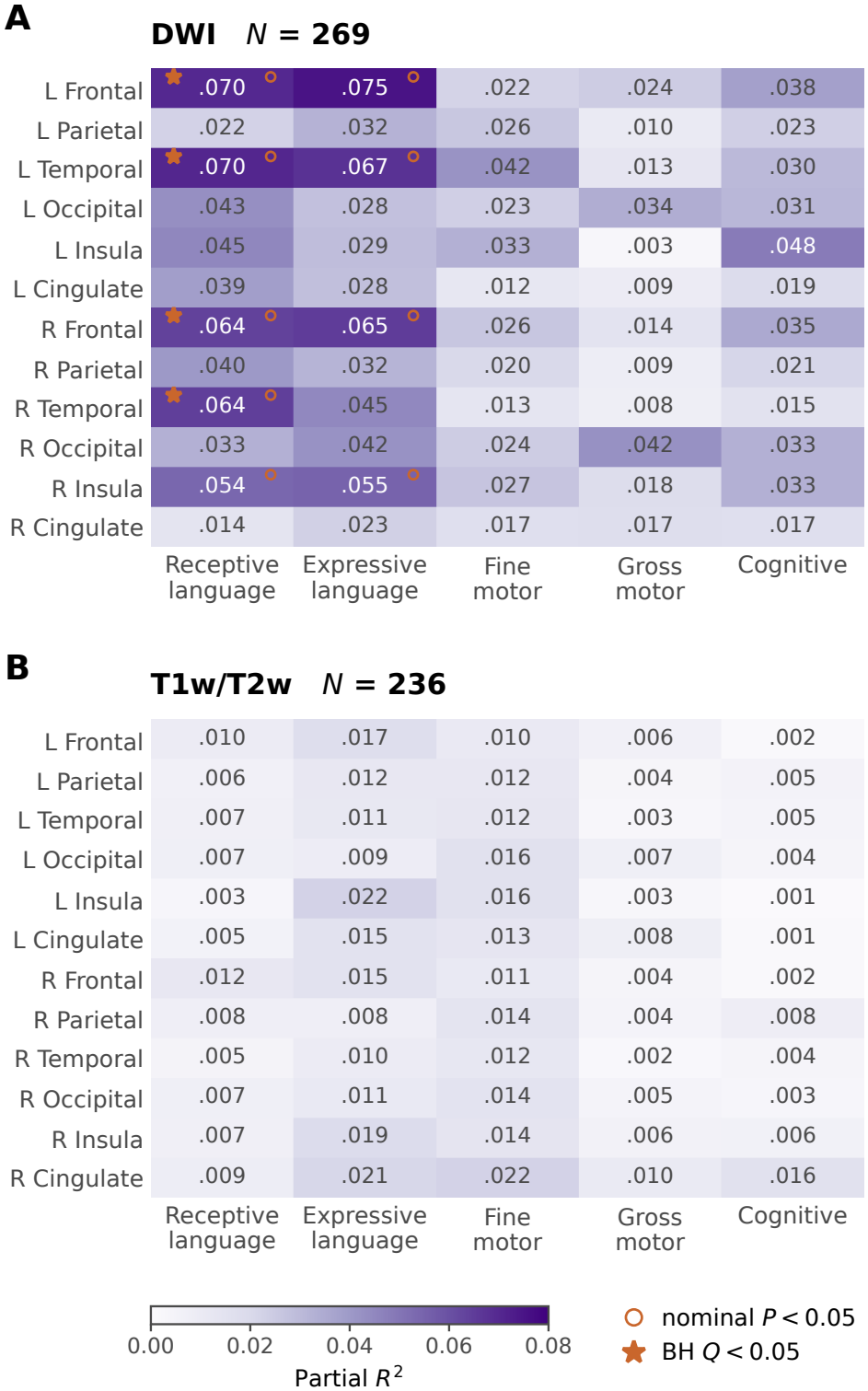
Associations between neonatal cortical imaging phenotypes and neurodevelopmental outcomes at approximately 19 months. All models were adjusted for PMA at scan and sex. Partial *R*^2^ measures the proportion of remaining outcome variance explained by the imaging features. In both panels, open circles indicate nominal *P* < 0.05, and stars indicate BH-adjusted *Q* < 0.05. BH correction was applied across the 12 region–hemisphere pairs for each developmental outcome within each imaging modality. **A**, Associations between regional diffusion MRI fingerprints and five Bayley-III outcomes. **B**, Corresponding associations for regional T1w/T2w profiles.

Cortical thickness, gray matter volume, and surface area were jointly associated with receptive language in bilateral parietal, left temporal, and left occipital cortex after adjustment for PMA at scan and sex (BH-adjusted *Q* = 0.012–0.038; partial *R*^2^ = 0.040– 0.060). In these regions, the three morphological measures accounted for 4.0–6.0% of the variance in receptive language scores unexplained by PMA at scan and sex. No significant regional morphological associations were identified for the other four developmental outcomes (Supplementary Section S3).

## Discussion

Our findings reveal widespread variations in the radial organization of cortical MRI properties with birth timing. At term-equivalent age, preterm- and term-born infants differed in both the depth-average level and shape of cortical profiles. This distinction was particularly evident for FWE-MD, for which profile shape differed between birth groups across all six cortical regions in both hemispheres, while depth averages differed in only a subset. Even among infants born at term, the shape of diffusion and T1w/T2w profiles varied with gestational age at birth.

Dendritic growth, axonal ingrowth, and synaptogenesis progress at different rates across cortical layers and regions [1–3]. Differences in these developmental processes may affect the laminar distribution of MRI properties across cortical depth without substantially altering their regional averages. Cortical-depth profiling provides an additional dimension for characterizing such developmental variation.

The higher cortical MD observed in preterm-born infants aligns with prior studies across different cohorts and cortical sampling approaches [14, 16, 30, 31], while findings for cortical FA have been more heterogeneous [32, 33]. These observations can be understood in the context of the sequential yet overlapping processes of cortical maturation during late gestation. The immature cortical plate consists of densely packed, radially arranged neurons with predominantly radial cellular processes [34, 35], an organization associated with high diffusion anisotropy [36]. As afferent axons enter the cortical plate, intensive dendritic differentiation and synaptogenesis progressively expand the neuropil [1, 34]. Increasing dispersion of neurite orientations contributes to the decline in cortical FA [37]. Increasing neuropil complexity and decreasing tissue water content contribute to the maturational decline in MD [14]. Around 38 weeks, MRI studies suggest that orientation dispersion begins to stabilize, accompanied by increases in FA and neurite density index in primary sensory and motor cortices [18]. Delayed dendritic arborization would therefore be expected to preserve higher cortical FA, as demonstrated experimentally in fetal sheep [7]. The higher MD and lower FA observed in our preterm-born infants may partly reflect reduced accumulation of neurites during late cortical maturation, particularly in regions where FA normally increases around term. This interpretation is consistent with previous reports of lower cortical neurite density index in preterm-born infants [16, 31].

An additional contributor to the higher MD and lower FA in preterm-born infants may be a greater proportion of freely diffusing water, which increases diffusivity and reduces anisotropy in conventional DTI [20, 38]. In our study, the group difference in FW fraction was particularly pronounced near the pial surface, where partial volume with extra-axial cerebrospinal fluid likely contributes to the measured diffusion signal. After free-water elimination, the MD difference was less pronounced near the pial surface but increased toward the cortex–white matter interface (Fig. 3). Lower FA in preterm-born infants also persisted after free-water elimination. These findings suggest that the observed diffusion differences cannot be fully attributed to an increased fraction of free water.

The prominence of FWE-MD differences toward the cortex–white matter interface is of particular interest in the context of cortical circuit formation. During fetal development, ingrowing fibers accumulate in the subplate before reaching their terminal targets within the cortical plate. Synaptogenesis progresses from deeper toward more superficial portions of the cortex [35, 39]. The spatial progression of cortical circuit formation may provide an anatomical basis for the depth-dependent diffusion differences observed around term. At this age, the subplate has largely resolved, but its remnant persists between cortical layer VI and gyral white matter [40]. Given the spatial resolution of diffusion MRI, contributions from these adjacent, actively maturing compartments cannot be separated from those of the deeper cortical layers.

Complementing the sensitivity of diffusion MRI to tissue microstructure, the T1w/T2w ratio reflects relaxation-dependent contrast arising from the physicochemical environment of the tissue. The accumulation of proteins and lipids, changes in water compartmentalization, and the formation of myelin during brain maturation influence both T1 and T2 relaxation [41]. Although the T1w/T2w ratio has been widely used to characterize intracortical myelination [21], myelination in the neonatal cortex remains limited. The contrast likely reflects broader changes in cortical tissue composition. The lower cortical T1w/T2w observed in our preterm-born infants aligns with previous regional observations, whose spatial distribution has been linked to the expression of genes associated with oligodendrocytes, microglia, and other non-neuronal cell populations in the fetal cortex [32]. The concurrent increase in MD and reduction in T1w/T2w in our cohort are consistent with a less advanced transition from a water-rich tissue environment toward one increasingly occupied by cellular processes and macromolecules.

The higher spatial resolution of structural MRI allows finer characterization of the cortical ribbon with reduced partial volume relative to diffusion MRI. While FWE-MD differences were more pronounced toward the cortex–white matter interface, the reduction in T1w/T2w extended throughout the cortical ribbon in all regions. The two contrasts thus revealed distinct radial patterns of prematurity-associated differences, although their different spatial resolutions may partly contribute to these observations. The intracortical maximum observed in the T1w/T2w depth profiles further highlights the heterogeneity of MRI contrast across the developing cortical ribbon. Laminar contrast is also evident on high-resolution ex vivo T2w MRI of the fetal brain (Fig. 1D). Histological studies have demonstrated cytoarchitectonic reorganization within the cortical plate accompanying the ingrowth of thalamocortical afferents and intracortical synaptogenesis [35, 42, 43]. The associated differentiation in neuronal packing and neuropil organization may contribute to depth-dependent MRI contrast in the developing cortex.

Birth marks a critical change in the environment in which the cerebral cortex develops. The transition from intrauterine to extrauterine life alters the supply of nutrients and oxygen, endocrine regulation, and the nature and timing of sensory stimulation. Preterm birth shifts this physiological and sensory transition to an earlier stage of cortical differentiation and circuit formation, potentially altering the coordination of these processes. Functional and structural maturation may follow different courses after preterm birth. Early extrauterine exposure has been associated with stronger functional connectivity in visual and auditory regions compared with age-matched fetuses and accelerated maturation of visual and tactile cortical responses [44, 45]. In contrast, white matter development, characterized by increasing T1w/T2w and decreasing MD, has been reported to proceed more slowly ex utero than in utero [46].

In the cerebral cortex, we found that birth timing was associated with the radial distribution of MRI properties at a given PMA at scan, even when depth averages were similar. This association extended to infants born at term, among whom earlier birth corresponded to a greater increase in FWE-MD from the pial surface to the cortex–white matter interface. Similarly, previous studies have linked gestational age at birth to brain volumes and white matter microstructure in healthy term-born infants [47]. These observations highlight the developmental relevance of gestational age at birth beyond the clinical definition of prematurity. Nonetheless, our findings cannot distinguish the influences of extrauterine exposure from those of prenatal conditions associated with earlier delivery. Altered brain development may precede premature delivery, as evidenced by reduced cortical volumes and functional connectivity in fetuses subsequently born preterm [48, 49].

During late gestation, cortical growth occurs predominantly through tangential expansion, accompanied by increasing gyrification and neuronal differentiation [50–52]. Reduced cortical surface area and gyrification at term-equivalent age have been widely documented following preterm birth [9, 11, 53]. In our cohort, absolute cortical surface area was similar between birth groups, but preterm-born infants had a smaller cortical surface area for a given intracranial volume. Cortical thickness and gray matter volume were greater in the preterm-born group. Similar morphological and microstructural alterations have been observed in preterm-born neonates [16, 54]. The coexistence of greater cortical thickness with higher MD and lower T1w/T2w ratio suggests that greater thickness does not necessarily indicate more advanced cortical maturation. Differences in tissue composition, including water content, may also contribute to the observed thickness differences.

Despite the widespread cortical MRI differences associated with preterm birth, associations with later neurodevelopment were concentrated in the language domain. The frontal and temporal distribution of the diffusion–language associations is consistent with the early functional organization of the language network. Cortical responses to speech emerge before birth [55], with temporal and inferior frontal regions participating in neonatal speech processing [56, 57]. Previous studies have also linked neonatal microstructure in non-primary auditory cortex to subsequent language development [58]. Cortical morphology was also associated with receptive language in the bilateral parietal, left temporal, and left occipital cortex, complementing previous findings that linked neonatal cortical surface area and curvature to language development [59]. In contrast, despite their sensitivity to birth timing, T1w/T2w profiles showed no significant associations with the neurodevelopmental outcomes assessed at 19 months.

These associations are best interpreted in light of the Bayley-III scoring convention. Scores were standardized against age-specific norms using time since the actual date of delivery for term-born children and time since the estimated date of delivery for preterm-born children. The choice of age reference has been shown to influence standardized developmental scores in infants born late and moderately preterm [60]. The selection of infants without major radiologically apparent brain abnormalities may also have limited the variability in developmental outcomes. More broadly, cortical maturation established around birth provides a foundation for subsequent functional development, but its relationship with functional abilities continues to evolve through postnatal maturation and experience. For instance, parent–child language interactions during infancy are associated with the development of language-related pathways, and interventions enriching these interactions can improve early language abilities [61, 62].

The proposed depth-resolved framework characterizes the radial distribution of cortical MRI properties using the reconstructed cortical surfaces as anatomical references. The relative depth coordinate describes anatomical position within the cortical ribbon and does not identify individual cortical layers. Differences in cortical thickness also mean that equivalent relative depths may correspond to different physical distances from the cortical surfaces. The spatial resolution of MRI also determines the precision with which depth-dependent alterations can be localized, particularly near the cortical boundaries where adjacent tissue compartments may contribute to the measured signals. The regional subdivision adopted in this study facilitates the systematic characterization of large-scale cortical alterations across complementary MRI measures. With reliable gyral and sulcal parcellation of the developing cortex, future investigations could further examine the distinct developmental trajectories of individual cortical areas. Longitudinal characterization of these phenotypes, from the neonatal period through infancy and early childhood, could reveal how cortical tissue organization evolves during typical and altered development, and how its developmental trajectories relate to emerging functional abilities.

## Methods

### Participants and study design

Participants from the developing Human Connectome Project (dHCP) were included. The dHCP study was approved by the UK Health Research Authority (Research Ethics Committee reference 14/LO/1169), and written informed consent was obtained from participating families before imaging and for release of anonymized data. Eligibility required T2w and diffusion MRI that passed visual quality control, PMA at scan ≥ 37.0 weeks, and a radiology score of 1 or 2. Infants were classified as preterm-born (gestational age at birth < 37.0 weeks) and term-born (≥ 37.0 weeks) groups. One session was retained per participant; when multiple sessions met eligibility criteria, the latest eligible session was selected. T1w/T2w analyses were restricted to participants with T1w MRI at the selected session; missing T1w data did not exclude participants from diffusion MRI analyses. Bayley association analyses used the outcome-linked subset of each imaging cohort. Cohort composition and distributions of birth age, scan age, and postnatal duration are presented in Fig. 1A–C.

### MRI acquisition and processing

MRI was acquired on a 3T scanner (Philips Achieva) using a dedicated 32-channel neonatal head coil. T1w and T2w images were acquired using fast spin-echo sequence in axial and sagittal stacks, with 0.8×0.8 mm^2^ in-plane resolution and 1.6 mm slices with 0.8 mm overlap. The stacks were combined into a 3D volume with 0.5 mm isotropic resolution using motion-corrected slice-to-volume reconstruction. We used the released neonatal anatomical-pipeline products [26], including bias-field-corrected T1w and T2w MRI, brain mask and Draw-EM tissue and regional segmentation; T1w image was rigidly aligned to the T2w image grid, where the anatomical segmentations were generated [63].

Diffusion MRI was acquired using a multiband spin-echo echo-planar sequence with TR/TE = 3800/90 ms, 1.5 × 1.5 mm^2^ in-plane resolution and 3 mm slices with 1.5 mm overlap. The protocol included three shells: 20 non-weighted volumes (*b* = 0), 64 diffusion-weighted volumes at *b* = 400 s/mm^2^, 88 volumes at *b* = 1000 s/mm^2^, and 128 volumes at 2600 s/mm^2^, each distributed across four phase-encoding directions [64, 65]. We used the released SHARD-preprocessed diffusion data, incorporating denoising, distortion correction, inter-slice intensity correction, and slice-to-volume reconstruction with a 1.5 mm isotropic spatial resolution [66].

### Cortical morphology measures

We quantified cortical morphology using the released native-space anatomical derivatives. Surface-based measurements used a common cortical vertex set defined by the anatomical exclusions described under cortical-depth sampling, with the same regional grouping. Cortical thickness was calculated as the mean of the surface-based thickness values within each region. Surface area was calculated from the mid-thickness meshes by distributing triangle areas to their vertices and summing vertex area within each analysis region. Cortical gray matter volume was derived from the Draw-EM cortical gray matter segmentation. These three measurements were summarized over the whole cortex and within the same region–hemisphere units used for the cortical-depth analyses. ICV was estimated separately from the Draw-EM segmentation of brain tissue, ventricular and extra-axial cerebrospinal fluid.

### Diffusion MRI measures

Standard diffusion tensor imaging (DTI) was fitted in native diffusion MRI space using the *b* = 0 and 1000 s/mm^2^ data, whereas free-water-eliminated DTI (FWE-DTI) was fitted using the *b* = 0, 400, and 1000 s/mm^2^ data [38, 67]. Five scalar maps were derived: DTI-FA and DTI-MD from standard DTI; FWE-FA, FWE-MD, and free-water fraction from FWE-DTI. The scalar maps were subsequently resampled into each participant’s 0.5 mm T2w grid using the released rigid transformation and trilinear interpolation. This resampling did not increase the intrinsic spatial resolution of the diffusion MRI signals.

### T1w/T2w processing

Spatial correspondence between the released rigidly aligned T1w and T2w images were verified. The T1w/T2w ratio was computed voxel-wise by dividing the bias-corrected T1w image by the corresponding T2w image, on their shared 0.5 mm T2w grid. Calculations were restricted to the brain region. Voxels with nonfinite input intensities or near-zero T2w intensities were treated as missing to avoid undefined or unstable division. Ratio values were retained without additional intensity normalization or calibration. Ratios computed from the corresponding images before bias-field correction were retained as a technical reference, while the bias-corrected ratio was used for the analyses.

### Cortical-depth sampling

We sampled the diffusion-derived measures and T1w/T2w ratio across the cortical ribbon defined by the released pial and white matter surfaces in each infant’s native space. Following prior work [68], we sampled *K* = 21 equally spaced positions along the straight segment connecting each pair of corresponding pial and white matter surface vertices. Relative cortical depth ranged from *d*_0_ = 0 at the pial surface to *d*_*K*−1_ = 1 at the white matter surface, with their corresponding MRI measurements obtained by trilinear interpolation. These positions represent relative depth within the cortical ribbon and do not correspond to individual histological layers.

We excluded the medial wall, vertices without regional labels, and vertices with both cortical thickness below 0.3 mm and a Draw-EM cerebellar tissue label. For each MRI measure, vertices with valid measurements at a minimum of 80% of depths were retained.

For each cortical region in each hemisphere, we calculated the median MRI measurement across eligible vertices at each of the 21 depths. This resulted in a 21-point regional depth profile 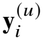 for participant *i* and analysis unit *u* = (*r, h, m*), where *r, h*, and *m* denote region, hemisphere, and MRI measure.

### Depth-profile representation

To distinguish the overall level of a cortical-depth profile from its shape, we fitted each regional profile 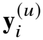 with a quadratic function using a fixed orthonormal polynomial basis [69]:

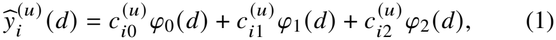

where *φ*_0_, *φ*_1_, and *φ*_2_ are the constant, centered linear, and quadratic basis functions. The quadratic representation captures changes in slope and accommodates a possible turning point within the cortical ribbon.

The level coefficient 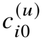 is proportional to the average MRI measurement across the 21 depths. The tilt coefficient 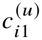 describes the linear variation from the pial surface toward the white matter surface, while the curvature coefficient 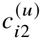 describes the bending of the profile. A positive tilt indicates an increasing linear component, and positive curvature indicates upward bending. The tilt and curvature components have zero mean across the sampled depths, allowing profile shape to vary without changing its average level.

The three coefficients, estimated by least-squares fitting, formed the vector 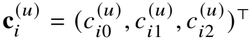 used in subsequent statistical analyses. The same basis functions were used across participants, cortical regions, hemispheres, and MRI measures. Detailed basis definitions, coefficient estimation, and assessment of the quadratic approximation are provided in Supplementary Section S2.

### Preterm–term group comparisons

To compare cortical-depth profiles between birth groups, we fitted a multivariate linear regression for each analysis unit *u*, using ordinary least squares:

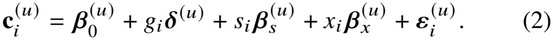

The three profile coefficients 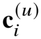 were the dependent variables, with birth group as the predictor of interest, and PMA at scan and sex as covariates. The model assumed a linear relationship between PMA and each profile coefficient, with the same slope in both birth groups. The estimated group coefficients 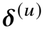 represented the adjusted preterm-minus-term differences in level, tilt, and curvature.

We assessed the statistical significance of the overall profile difference using Hotelling’s *T*^2^ test, which evaluates the three coefficients jointly while accounting for their residual correlations [70]. BH correction was applied separately to the 60 diffusion MRI tests and the 12 T1w/T2w tests, with *Q* < 0.05 defining statistical significance.

We quantified the magnitude of group separation using the Mahalanobis distance (*D*) between the adjusted group centers. This distance accounts for the variability and correlations among the three profile coefficients, which we estimated from the regression residuals. The estimated group coefficients were also used to reconstruct the direction and magnitude of group differences across cortical depth.

For diffusion MRI, we estimated 95% confidence intervals for the group coefficients and Mahalanobis distance using 5,000 bootstrap replicates, resampling families with replacement within each birth group. Detailed covariate checks and group-by-sex interaction analyses are provided in Supplementary Section S4.

For cortical morphology, we compared birth groups by fitting a linear regression for each morphological measurement, with adjustment for PMA at scan and sex. Cortical thickness was analyzed in millimeters, while cortical gray matter volume and surface area were log-transformed, with group differences reported as percentages. Additional models for gray matter volume and surface area included log-transformed ICV as a covariate to account for differences in overall intracranial size. BH correction was applied across the 12 regional tests for each cortical measurement and model specification. Whole-cortex and ICV comparisons were not included in the regional BH correction.

### Profile-shape decomposition and depth localization

To determine whether group differences involved overall profile level, depth-dependent shape, or both, we used the regression model described above to test the group difference in the level coefficient and the joint difference in the tilt and curvature coefficients. BH correction was applied to the level and shape tests independently, each across 60 diffusion MRI profiles or 12 T1w/T2w profiles. Profiles with a significant overall group difference were classified according to whether level, shape, or both differed between groups (*Q* < 0.05).

To characterize how group differences varied across cortical depth, we returned to the original 21-point regional profiles without imposing the quadratic representation. We fitted a linear regression at each sampled depth, with the regional median MRI measurement as the dependent variable, birth group as the predictor of interest, and PMA at scan and sex as covariates. The estimated group coefficient 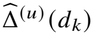 represented the adjusted preterm-minus-term difference at depth *d*_*k*_. Pointwise 95% confidence intervals were estimated from the *t* distribution with the residual degrees of freedom (341 for diffusion MRI, 300 for T1w/T2w).

For profiles with a significant overall group difference, we used a cluster-mass permutation test to identify contiguous depth intervals with statistical evidence of a group difference [71]. Adjacent depths with group differences in the same direction and nominal two-sided *P* ≤ 0.05 formed a cluster. The cluster mass was calculated as the sum of absolute *t* statistics across its constituent depths.

Cluster significance was assessed using 10,000 Freedman–Lane permutations [72], in which residual profiles from the regression model without birth group were shuffled across participants, preserving the correlations between depths. For each permutation, we refitted the group model and recorded the largest cluster mass across the cortical ribbon. Observed clusters were considered significant at *P*_clust_ < 0.05. This procedure accounts for multiple comparisons across the 21 depths within each profile, but not across profiles. Statistical significance applies to the cluster as a whole, not to individual depths.

### Cortical-depth profiles in relation to birth timing

To investigate how cortical-depth profiles varied with gestational age at birth beyond the categorical preterm–term comparison, we fitted a multivariate linear regression across all participants within each imaging modality. The independent variables were gestational age at birth (*b*_*i*_), postnatal duration (*w*_*i*_ = *s*_*i*_ − *b*_*i*_), and sex:

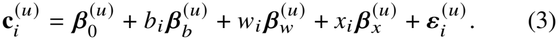

All ages and durations were measured in weeks. At a fixed PMA, one week earlier birth corresponds to one additional week of postnatal development and one fewer week of prenatal development. The corresponding difference in the three profile coefficients is

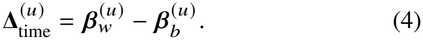

We tested these differences jointly using Hotelling’s *T*^2^ test and quantified their magnitude using Mahalanobis distance. As in the preterm–term comparison, we further distinguished associations with profile level and shape. To assess whether the associations extended to infants born at term, we repeated the linear analysis in this subgroup. For each analysis, BH correction was applied separately to the overall, level, and shape tests within each imaging modality (60 diffusion and 12 T1w/T2w profiles).

To visualize how cortical-depth profiles varied with birth timing, we reconstructed the model-predicted profiles for birth at 26, 29, 35, 37, and 40 weeks, with PMA at scan fixed at 41 weeks and the sex indicator set to its mean within each imaging cohort (Fig. 5B). We also calculated the differences between profiles predicted for birth at 35 and 40 weeks and the 37-week reference profile (Fig. 5C). These differences were reported in the original units of each MRI measure, with pointwise 95% confidence intervals derived from the regression model.

To assess departures from linearity, we replaced the linear birth-age term with a four-knot restricted cubic spline [73], retaining postnatal duration and sex as independent variables. The additional nonlinear terms were tested jointly across the three profile coefficients using Wilks’ Λ with Rao’s approximate *F* transformation [70]. BH correction was applied to the nonlinearity tests independently of the linear association tests within each imaging modality.

### Associations with neurodevelopmental outcomes

Associations with later neurodevelopment were evaluated using Bayley-III receptive communication, expressive communication, fine motor, and gross motor scaled scores, together with the cognitive composite score. Age-standardized scores were used as provided in the dHCP release, with age correction for prematurity incorporated into the original Bayley-III scoring procedure. The analysis included 269 participants with diffusion MRI profiles and 236 with T1w/T2w profiles, all with complete scores across the five outcomes. Cortical morphology was analyzed in the same participants as diffusion MRI.

To investigate the joint association of the five diffusion MRI measures with neurodevelopment, we combined their level, tilt, and curvature coefficients into 15 imaging features for each cortical region in each hemisphere. These features were standardized across participants and reduced to seven principal components using principal component analysis (PCA) [74]. The same components were used across all five neurodevelopmental outcomes, without reference to the outcome scores during PCA. For T1w/T2w ratio, the three profile coefficients were used directly. For cortical morphology, gray matter volume and surface area were log-transformed, and all three morphological measurements, including cortical thickness, were standardized across participants.

For each neurodevelopmental outcome and anatomical region in each hemisphere, we fitted a linear regression with the Bayley-III score as the dependent variable, the regional imaging features as predictors, and PMA at scan and sex as covariates:

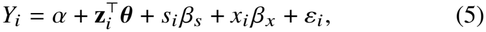

where *Y*_*i*_ is the Bayley-III score and **z**_*i*_ contains the regional imaging features. Separate models were fitted for diffusion MRI, T1w/T2w ratio, and cortical morphology. For diffusion MRI and T1w/T2w ratio, additional models included birth group as a covariate to assess associations independent of average differences between birth groups.

We tested the joint association of the imaging features with each outcome using a partial *F*-test, comparing regression models with and without the imaging predictors while retaining the same covariates. Association magnitude was quantified using partial *R*^2^, which measures the fraction of residual outcome variance explained by the imaging predictors.

BH correction was applied across the 12 anatomical units for each imaging representation, neurodevelopmental outcome, and model specification, with *Q* < 0.05 defining statistical significance. We estimated 95% confidence intervals for partial *R*^2^ using 5,000 bootstrap replicates at the family level, following the resampling procedure described above. The imaging representations were kept fixed during bootstrapping.

## Data availability

All data needed to evaluate and reproduce the results in the paper are present in the paper and/or the Supplementary Materials. This study did not generate new materials. The dHCP imaging and neurodevelopment outcome data used in this work are available through the National Institute of Mental Health Data Archive (NDA Collection 3955, https://nda.nih.gov/).

## Code availability

Analysis code supporting the findings of this study will be made available at [repository].

## Acknowledgements

Data were provided by the developing Human Connectome Project, KCL-Imperial-Oxford Consortium funded by the European Research Council under the European Union Seventh Framework Programme (FP/2007-2013)/ERC grant agreement no. 319456. We are grateful to the families who generously participated in this study.

## Author contributions

Conceptualization: B.L., C.J., and D.K. Methodology: B.L., C.J., L.P., S.K.W., P.E.G., and D.K. Validation: B.L., C.J., S.V., L.P., Y.L., C.K.R., P.E.G., and D.K. Formal analysis: B.L. Data curation: B.L. Writing-original draft: B.L. Writing-review and editing: all authors. Supervision: C.J., L.P., C.K.R., S.K.W., P.E.G., and D.K. Project administration: B.L. and D.K. Funding acquisition: D.K.

